# Extracellular vesicle sja-miR-190-5p derived from *Schistosoma japonicum* eggs inhibits hepatic stellate cell activation directly and indirectly through modulation of Kupffer cells

**DOI:** 10.64898/2026.12.21.775773

**Authors:** Shiyu Zhu, Zhigang Lu, Lu Liu, Chantao Fang, Xiaoli Yan, Yanyan Zhang, Guofeng Cheng

## Abstract

Blood fluke infection leading to host liver fibrosis is driven principally by egg-induced granulomatous inflammation and hepatic stellate cell (HSC) activation. Extracellular vesicles (EVs) released by parasite eggs have been shown to contribute to the pathological outcomes of host–parasite communication; however, their regulatory roles in the hepatic microenvironment need to be further characterized. Here, using small RNA sequencing, we identified sja-miR-190-5p as a highly enriched miRNA cargo in *Schistosoma japonicum* (*S. japonicum*) egg EVs. Interestingly, this miRNA was most abundant in Kupffer cells (KCs), followed by primary HSCs, in the livers of hosts infected with *S. japonicum*. Strikingly, sja-miR-190-5p markedly suppressed the proliferation and migration of HSCs (JS1 cell line), with significant reductions in α-SMA and collagen expression. Additionally, sja-miR-190-5p reduced the expression of pro-inflammatory genes in KCs. Further studies indicated conditioned medium as well as the corresponding EVs from sja-miR-190-5p mimic-transfected KCs suppressed JS1 cell activation, proliferation, and migration. Mechanistically, we identified *Arpc5* as a previously unrecognized target of sja-miR-190-5p, which could regulate cytoskeletal organization and phagocytic activity in KCs, thereby contributing to HSC activation. Collectively, these findings define a dual regulatory role of *Schistosoma* miR-190-5p, comprising both direct and KC-mediated indirect suppression of HSCs, and indicate that *S. japonicum* egg EV miR-190-5p serves as a multi-faceted regulator of schistosomiasis-associated liver fibrosis.

## 1. Introduction

Schistosomiasis, caused by blood flukes of the genus *Schistosoma,* is a neglected tropical and zoonotic disease and remains an important public health concern worldwide[1, 2]. More than 230 million people are estimated to be infected globally [3]. *Schistosoma japonicum* (*S. japonicum*) causes schistosomiasis predominantly in China and the Philippines that is an important cause of hepatic fibrosis in endemic areas[3, 4]. During infection, eggs produced by adult worms are deposited in the liver of the definitive host, where they induce granulomatous inflammation and progressive liver fibrosis [2, 3, 5].

Hepatic stellate cells (HSCs) are the principal fibrogenic cells in liver fibrosis. In response to egg-induced tissue injury and inflammatory signals, quiescent HSCs acquire an α-SMA-positive myofibroblast-like phenotype and drive excessive extracellular matrix deposition[5, 6]. Beyond initiating tissue injury and inflammation, trapped schistosome eggs also release bioactive molecules that can influence cells in the host liver, providing a potential molecular link between egg deposition and fibrotic progression[1]. Functionally, exosome-like vesicles released by adult *S. japonicum* worms have been shown to activate macrophages and shift them to a pro-inflammatory phenotype, with increased iNOS and TNF-α expression[7]. Studies focusing on egg-derived extracellular vesicles (EVs) have shown that several miRNAs such as Sja-miR-71a[8] and miRNA-33[9] are involved in liver fibrosis. Other schistosome miRNAs, including sja-let-7 and egg-derived miR-30, have also been implicated in the regulation of HSC activation and hepatic fibrosis[10, 11]. In our previous study, we found that EVs released from adult schistosomes are predominantly taken up by host monocytes and then transfer EV miRNA cargo into the recipient cells[12], suggesting that monocytes play an important interactive role between pathogen EVs and host immune cells. In the liver, Kupffer cells (KCs) serve as resident macrophages that contribute substantially to HSC activation [13, 14]. However, whether KCs regulated by schistosome egg EV cargo contribute to HSC activation remains poorly characterized.

In the present study, we found that *S. japonicum* miR-190-5p (sja-miR-190-5p) is highly abundant in egg-derived EVs and exerts a dual regulatory effect during host–parasite communication in schistosomiasis-associated liver fibrosis: directly inhibiting HSCs and indirectly suppressing HSC activation through the modulation of Kupffer cells.

## 2. Materials and methods

### 2.1. Animal ethical statement

The animal protocol in the present study was approved by the Animal Ethics Committee of Shanghai 10^th^ People Hospital of Tongji University (ID number: SHDSYY-2023-P0036).

### 2.2. Collection of extracellular vesicles from *Schistosoma japonicum* eggs

The life cycle of *S. japonicum* (Jiangxi isolate) was maintained in BALB/c mice and New Zealand white rabbits (Shanghai JieSiJie Laboratory Animal Co., Ltd, Shanghai, China). *Oncomelania hupensis* snails were obtained from Jiangxi Institute of Parasitic Disease Control and Prevention, Jiangxi, China. Mice and rabbits were percutaneously exposed to approximately 30 and 2000 cercariae, respectively, via the abdominal skin. At indicated days post-infection (dpi), animals were euthanized, and livers were harvested for egg isolation as previously described[15]. Egg-derived EVs were subsequently isolated from the culture supernatant of *S. japonicum* eggs by differential ultracentrifugation, following a previously described protocol with brief modifications [16].

### 2.3. Histological and immunohistochemical staining

Liver tissue samples were fixed in 4% paraformaldehyde, embedded in paraffin, and sectioned into 4 μm thick slices. Hematoxylin and eosin (H&E), Masson’s trichrome, and α-smooth muscle actin (α-SMA) immunohistochemical staining were performed by Wuhan Servicebio Technology Co., Ltd. (Wuhan, China) according to standard protocols. Stained sections were subsequently examined and photographed under a light microscope.

### 2.4. Isolation of primary hepatic stellate cells and Kupffer cells

Primary mouse hepatic stellate cells (HSCs) and Kupffer cells (KCs) were isolated via in situ liver enzymatic perfusion followed by iodixanol density-gradient centrifugation, following a previous publication with brief modifications [17, 18]. Briefly, animals were anesthetized, and the liver was perfused through the portal vein with D-Hank’s solution to eliminate blood. Then, the liver was perfused with collagenase IV (17104019, Thermo Scientific, USA) digestion buffer in HBSS (14175079, Thermo Scientific, USA) containing 0.005% DNase I (10104159001, Roche, Switzerland) and 0.1% pronase E (CP9141, Coolaber, China). After perfusion, the liver was excised, minced, and further digested in the digestion buffer at 37℃ for 30 min with gentle agitation. The resulting cell suspension was sequentially filtered through 70- and 40-μm cell strainers (SWSW-0002 and SWSW-0001, Titan, China).

The filtrate was centrifuged at 100 × g for 3 min to remove large debris and hepatocytes. The resulting supernatant was further centrifuged at 400 × g for 8 min to pellet non-parenchymal cells. The obtained cell pellet was resuspended in D-Hank’s solution and subjected to density-gradient centrifugation using 12% iodixanol (AB286850, Abcam, UK) at 1280 × g for 25 min at 4℃. The interphase enriched with HSCs was collected and washed twice with D-Hank’s solution. The lower fraction containing KCs was further resuspended and separated by density-gradient centrifugation using 20% iodixanol at 1280 × g for 25 min at 4℃. The interphase containing KCs was harvested and washed twice with D-Hank’s solution before downstream analyses.

### 2.5. miRNA profiling of *Schistosoma japonicum* egg-derived extracellular vesicles

Small RNA sequencing was carried out on an Illumina platform at the BGI (Shenzhen, China) company. The sequencing data were used to characterize the miRNA expression profile of *S. japonicum* egg-derived EVs and to identify candidate miRNAs for further experimental validation.

### 2.6. RNA Preparation and Real-Time quantitative PCR (RT-qPCR)

Total RNAs from livers or cells with different treatments was extracted using TRIzol Reagent (Thermo Scientific, USA) according to the manufacturer’s instructions. The transcript levels of sja-miR-190-5p, *Acta2, Col1a1, Col3a1, Tgfb1, Timp1, Arpc5, Nos2, Il1b, Tnf, and Il10* were determined using a SYBR Green Master Mix kit (Q331-02, Vazyme, China). *U6* snRNA or *Gapdh* were used as endogenous controls to normalize the real-time PCR data, and the relative expression was calculated. All reactions were performed at least thrice. The primers involved in this study are listed in Table S1.

### 2.7. Cell culture and transfection

Mouse JS1 cells were kindly gifted by the Institute of Tropical Medicine, Naval Medical University (Shanghai, China). ImKC cells were generously provided by the research group of Prof. Qiang Ma at Southern Medical University (Guangzhou, China). Cells were cultured in endotoxin-free DMEM, containing 10% fetal bovine serum (F103-01, Vazyme, China), 4mM L-glutamine, and 1% antibiotics (BL142A, Sangon Biotech, China), and maintained in an incubator (37℃, 5% CO2, 95% humidity). For transfection, cells were cultured in 12-well plates and grown to approximately 70% confluence. The optimal concentration of sja-miR-190-5p mimics was determined through preliminary titration experiments at 60, 80, and 100 nM. Cells were then transfected with 80 nM sja-miR-190-5p mimics, 80 nM sja-miR-190-5p inhibitor, or their corresponding negative controls (GenePharma, Shanghai, China) using Lipomaster 3000 Transfection Reagent (TL301-01, Vazyme, China), following the manufacturer’ s instructions. The sja-miR-190-5p mimics and corresponding controls involved in this study are listed in Table S2.

For *Arpc5* knockdown, cells were transfected with 200 nM *Arpc5* siRNA or control siRNA (GenePharma, Shanghai, China) using Lipomaster 3000 Transfection Reagent. Knockdown efficiency was evaluated by qPCR at 24, 36, and 48 h post-transfection. For subsequent experiments involving *Arpc5* knockdown, cells were harvested 48 h after transfection. The siRNA sequence and corresponding controls involved in this study are listed in Table S2.

### 2.8. Isolation of ImKC-derived EVs and treatment of JS1 cells

ImKCs were transfected with sja-miR-190-5p mimics or control miRNA mimics for 6 h and then cultured in fresh medium without mimics for a further 18 h. EVs were isolated from the conditioned medium of each group using Total Exosome Isolation Reagent (from cell culture media) (4478359, Thermo Scientific, USA). EV morphology was examined by transmission electron microscopy as described previously[19]. Total protein in each EV preparation was quantified using a bicinchoninic acid (BCA) assay.

JS1 cells were treated with EVs from either group at a final EV protein concentration of 20 μg/mL. EVs isolated from sja-miR-190-5p mimic-transfected ImKCs were additionally subjected to heat treatment at 95 °C for 15 min and used as a control.

### 2.9. Cell proliferation assay

Cell proliferation was evaluated using the Cell Counting Kit-8 (CCK-8) assay (40203ES76, Yeasen, China), following the manufacturer’s instructions. JS1 cells were seeded into 96-well plates at an appropriate density and cultured to approximately 50% confluence, and then transfected with 80 nM sja-miR-190-5p mimics, sja-miR-190-5p inhibitor, or corresponding negative controls. For conditioned medium collection, Kupffer cells were subjected to the same transfection procedures. At 20 hours post-transfection or treatment, CCK-8 reagent was added to each well daily and incubated for 4 hours at 37°C, followed by absorbance measurement at 450 nm using a microplate reader. Cell proliferation was monitored for five consecutive days. Relative cell proliferation was calculated as follows: relative cell proliferation = (OD₄₅₀ of treated cells − OD₄₅₀ of cell-free wells)/(OD₄₅₀ of untreated cells − OD₄₅₀ of cell-free wells).

### 2.10. Wound healing assay

Cell migration was assessed using a wound healing assay. Before cell seeding, reference lines were marked on the undersurface of 12-well plates. JS1 cells were seeded at a density of 5 × 10⁵ cells per well and cultured until a near-confluent monolayer was established. A linear scratch wound was introduced perpendicular to the reference line using a sterile 200-μl pipette tip. Detached cells were removed by two washes with PBS, after which the medium was replaced with low-serum medium containing 2% fetal bovine serum (F103-01, Vazyme, China). Cells were then directly transfected with 80 nM sja-miR-190-5p mimics, sja-miR-190-5p inhibitor, or corresponding negative controls, respectively. Alternatively, cells were treated with conditioned medium derived from Kupffer cells mentioned above. Images of the wound region were captured at 0 h and 24 h post-scratching. Wound area was quantified using ImageJ software, and the wound closure rate was calculated as: wound closure rate (%) = [(wound area at 0 h − wound area at 24 h) / wound area at 0 h] × 100%.

### 2.11. Immunofluorescence staining

JS1 cells were seeded on glass coverslips and cultured until reaching approximately 50% confluence before treatment. The cells were either directly transfected as mentioned above or treated with conditioned medium collected from Kupffer cells. For the *Arpc5* knockdown, conditioned medium was collected 48 h post-transfection and subsequently applied to JS1 cells. At 48 h post-treatment, the cells were washed three times with PBS and fixed with 4% paraformaldehyde for 15 min at room temperature. Then, the washed cells were permeabilized with 0.1% Triton X-100 and blocked with 5% non-fat milk for 1 h at room temperature. Subsequently, cells were incubated with primary antibodies against α-SMA (ab7817, Abcam) and Collagen I/III (ab34710, Abcam) at a dilution of 1:500 overnight at 4°C. After three PBS washes, the cells were probed with HRP-conjugated goat anti-rabbit (SE134, Solarbio, China) or goat anti-mouse secondary antibody (ab7068, Abcam, UK) for 1 h at room temperature at a dilution of 1:400, followed by incubation with TSA-Cy3 (60406ES03, Yeasen, China) or TSA-Cy5 reagent (60407ES03, Yeasen, China) for 10 min. Nuclei were counterstained using DAPI (1 μg/mL) (C1006, Beyotime, China) for 10 min. Finally, the coverslips were mounted with anti-fade mounting medium, and images were acquired using a confocal microscope.

### 2.12. F-actin staining and Phagocytic activity

F-actin organization in KCs was visualized using fluorescently labeled phalloidin (R32273, Yuanye, China) following the manufacturer’s protocol, and images were acquired using a confocal microscope. Phagocytic activity in KCs was assessed using a Cell Meter fluorescence-based phagocytosis assay kit (AAT Bioquest, USA) according to the manufacturer’s instructions. Confocal images were acquired from 3–5 fields of view per group. The percentage of phagocytosis-positive cells was calculated as the number of positive cells divided by the total number of cells.

### 2.13. RNA sequencing and target gene prediction

ImKCs were transfected with control mimics or sja-miR-190-5p mimics, with three samples per group. Total RNA was extracted and submitted to Beijing Tsingke Biotech Co., Ltd. (Beijing, China) for RNA sequencing. Differentially expressed genes (DEGs) were identified using DESeq2 (v1.26.0) with thresholds of at least 1.3-fold change and adjusted p < 0.05. Gene set enrichment analyses were performed using the clusterProfiler R package (v3.14.0). Potential target genes of sja-miR-190-5p were predicted using miRDB (https://mirdb.org/) and TargetScan (https://www.targetscan.org/) and subsequently intersected with the downregulated genes identified by RNA sequencing.

### 2.14. Statistical analysis

All statistical analyses were performed using GraphPad Prism 9 software. Comparisons between groups were analyzed using Student’s *t*-test or one-way ANOVA. *P* ≤ 0.05 was considered statistically significant.

## 3. Results

### 3.1. RNA sequencing analysis of miRNA cargo from *S. japonicum* egg EVs

A murine model of *S. japonicum* infection was successfully established. Compared with healthy controls, infected mice at 45 days post-infection (dpi) exhibited marked hepatic inflammation such as granuloma formation, collagen deposition, and increased α-SMA expression, indicating the pathology of liver fibrosis (**Fig. 1A**). Then, *S. japonicum* eggs were collected from the livers of infected mice and extracellular vesicles (EVs) were isolated from the cultured eggs. Total RNAs from EVs was subject to isolation and then analyzed by RNA-seq. The top 20 most abundant EV miRNAs were shown in **Fig. 1B**. We selected sja-miR-190-5p for further functional analysis since its was relatively abundant and its function was unknown. Next, we validated that sja-miR-190-5p was indeed significantly enriched in the liver of infected mice (**Fig. 1C**). Importantly, by isolating primary KCs and HSCs of infected mice, we revealed that sja-miR-190-5p was most abundant in primary KCs, followed by HSCs (**Fig. 1D**), suggesting that the *S. japonicum* egg EV-derived sja-miR-190-5p is predominantly taken up by KCs.

**Figure 1.**
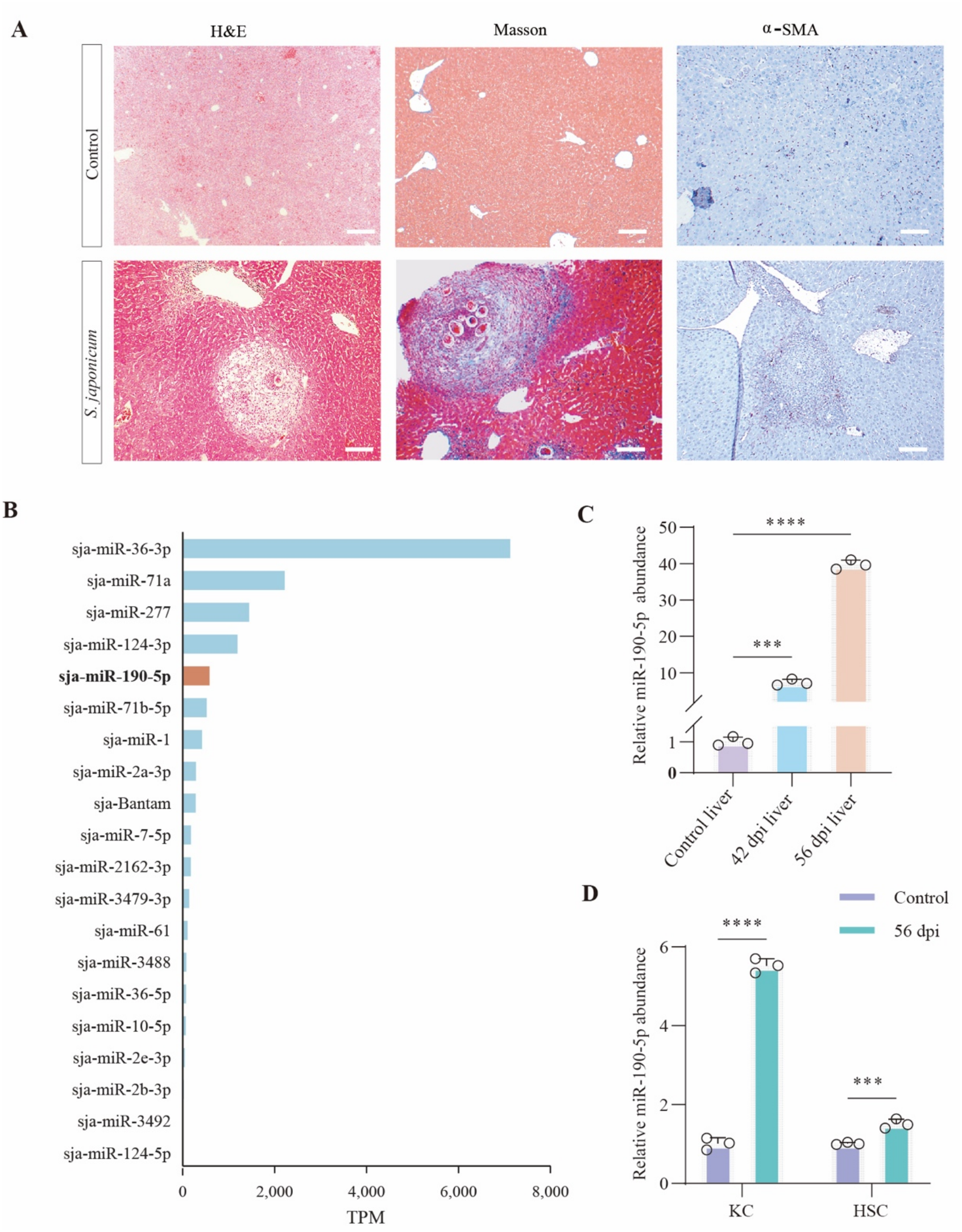
RNA-seq analysis of miRNA cargo from *S. japonicum* egg extracellular vesicles. (A) Representative H&E, Masson’s trichrome, and α-SMA staining of liver sections from control and *S. japonicum*-infected mice at 45 days post-infection (dpi). Scale bars, 50 μm. (B) Top 20 miRNA cargo from *S. japonicum* egg extracellular vesicles as identified by RNA-seq, ranked by TPM abundance. (C) Relative abundance of sja-miR-190-5p in livers of control and *Schistosoma japonicum*-infected BALB/c mice at 42- and 56-days post-infection (dpi). (D) Relative abundance of sja-miR-190-5p in Kupffer cells (KCs) and hepatic stellate cells (HSCs) isolated from the livers of control mice and 56-dpi mice. Data are presented as mean ± SD. \*\*\**P* < 0.001, \*\*\*\**P* < 0.0001.

### 3.2. Sja-miR-190-5p inhibits HSC activation, proliferation and migration

As sja-miR-190-5p was detected in both primary HSCs and KCs isolated from *S. japonicum*-infected mice, we further investigated its effects on these two cell types. Previous studies have shown that several schistosome-derived miRNAs directly regulate HSC activation [8, 10, 11]. We therefore first examined the direct effects of sja-miR-190-5p on HSCs by transfecting JS1 cells with sja-miR-190-5p mimics. After dosages optimization, we found that transfection with sja-miR-190-5p mimics significantly decreased the mRNA expression of *Acta2* and *Col1a1,* whereas co-transfection with sja-miR-190-5p inhibitor partially reversed these effects (**Fig. 2A**). Immunofluorescence analyses further demonstrated that transfection of sja-miR-190-5p mimics significantly decreased the expression of α-SMA and Collagen I/III in JS1 cells, whereas co-transfection of sja-miR-190-5p inhibitor largely reversed this effect (**Fig. 2B**). Furthermore, CCK-8 assays demonstrated that sja-miR-190-5p significantly inhibited the proliferation of JS1 cells, whereas co-transfection with sja-miR-190-5p inhibitor partially attenuated this effect (**Fig. 2C**). Similarly, wound healing assays revealed that sja-miR-190-5p influenced the migratory capacity of JS1 cells, and this inhibitory effect was partially reversed by further co-transfection of sja-miR-190-5p inhibitor (**Fig. 2D and 2E**). Collectively, these results demonstrate that sja-miR-190-5p can inhibit the activation, proliferation, and migration of HSCs, indicating its direct anti-fibrotic role.

**Figure 2.**
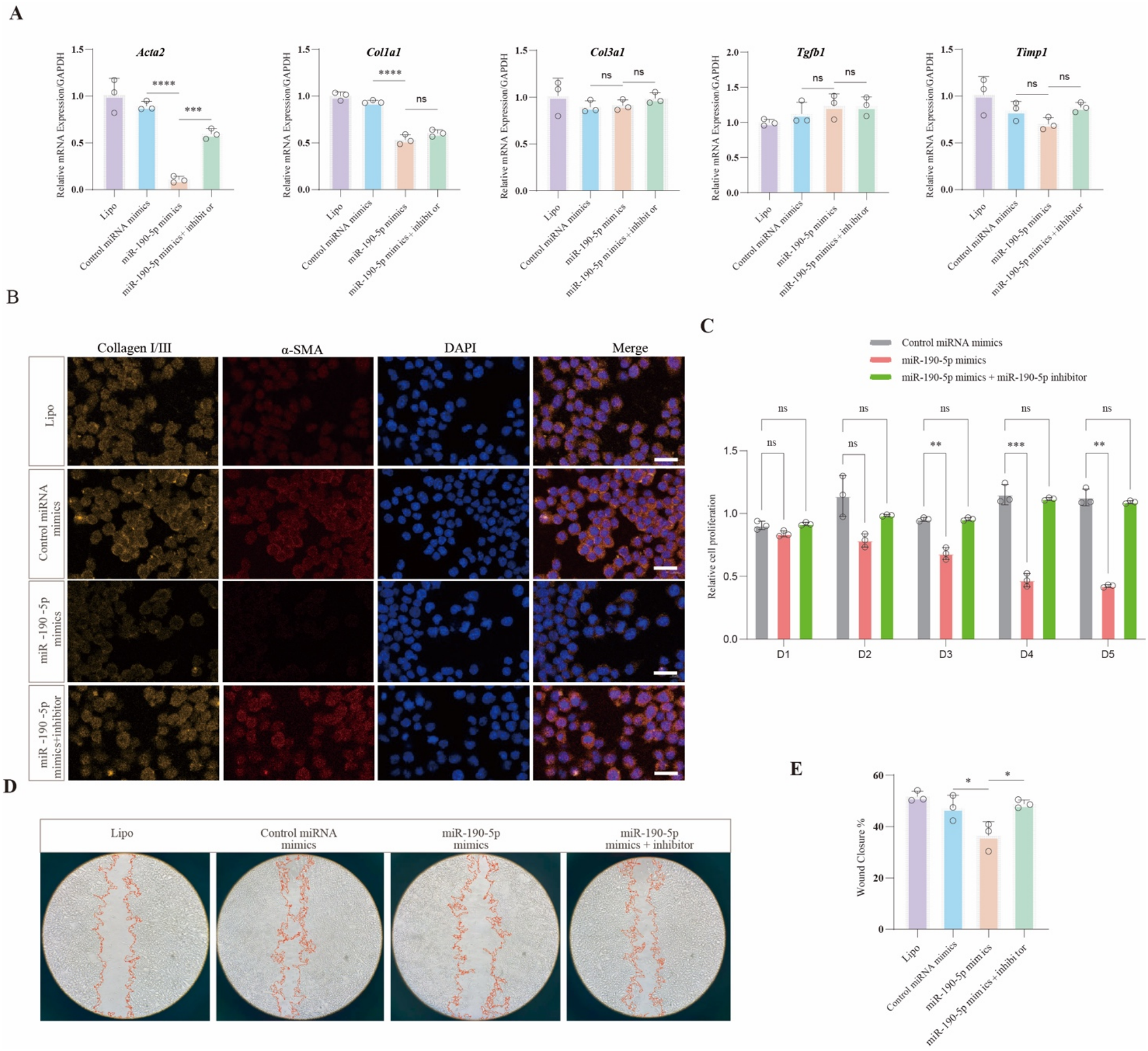
Sja-miR-190-5p inhibits HSC activation, proliferation and migration. (A) RT-qPCR analysis of HSC activation-related genes (*Acta2*, *Col1a1*, *Col3a1*, *Tgfb1,* and *Timp1*) in JS1 cells transfected with sja-miR-190-5p mimics. (B) Immunofluorescence analysis of Collagen I/III and α-SMA in JS1 cells transfected with control miRNA mimics, sja-miR-190-5p mimics, or sja-miR-190-5p mimics combined with the sja-miR-190-5p inhibitor as well as Lipofectamine alone (Lipo). Scale bars, 20 μm. (C) CCK-8 assay showing the effect of sja-miR-190-5p mimics transfection on HSC proliferation. (D) Representative images of wound healing assay showing the effect of sja-miR-190-5p mimics on JS1 cell migration transfected with control miRNA mimics, sja-miR-190-5p mimics, or sja-miR-190-5p mimics combined with the sja-miR-190-5p inhibitor as well as Lipofectamine alone (Lipo). (E) Quantitative analysis of result from (D) using Image J. Data in A, C and E are presented as mean ± SD. ns, not significant; \**P* < 0.05, \*\**P* < 0.01, \*\*\**P* < 0.001, \*\*\*\**P* < 0.0001.

### 3.3. Sja-miR-190-5p suppresses the pro-inflammatory gene expression in Kupffer cells

Because the elevation of sja-miR-190-5p levels was more pronounced in primary KCs than in HSCs from *S. japonicum*-infected mice (**Fig. 1D**), and given the important role of KCs in regulating hepatic inflammation and HSC activation, we next investigated whether sja-miR-190-5p affected the inflammatory phenotype of KCs. Transfection with sja-miR-190-5p significantly reduced the transcript levels of *Nos2* and *Il1b* (**Fig. 3A**). These effects were partially reversed by co-transfection with the inhibitor (**Fig. 3A**). Consistently, immunofluorescence analysis showed reduced expression of iNOS and CD86 in Immortalized Mouse Kupffer Cell Line (ImKC) cells transfected with sja-miR-190-5p mimics, whereas co-transfection of its inhibitor partially restored their expression (**Fig. 3B**). Overall, these findings demonstrate that sja-miR-190-5p influence the pro-inflammatory gene expression in KCs.

**Figure 3.**
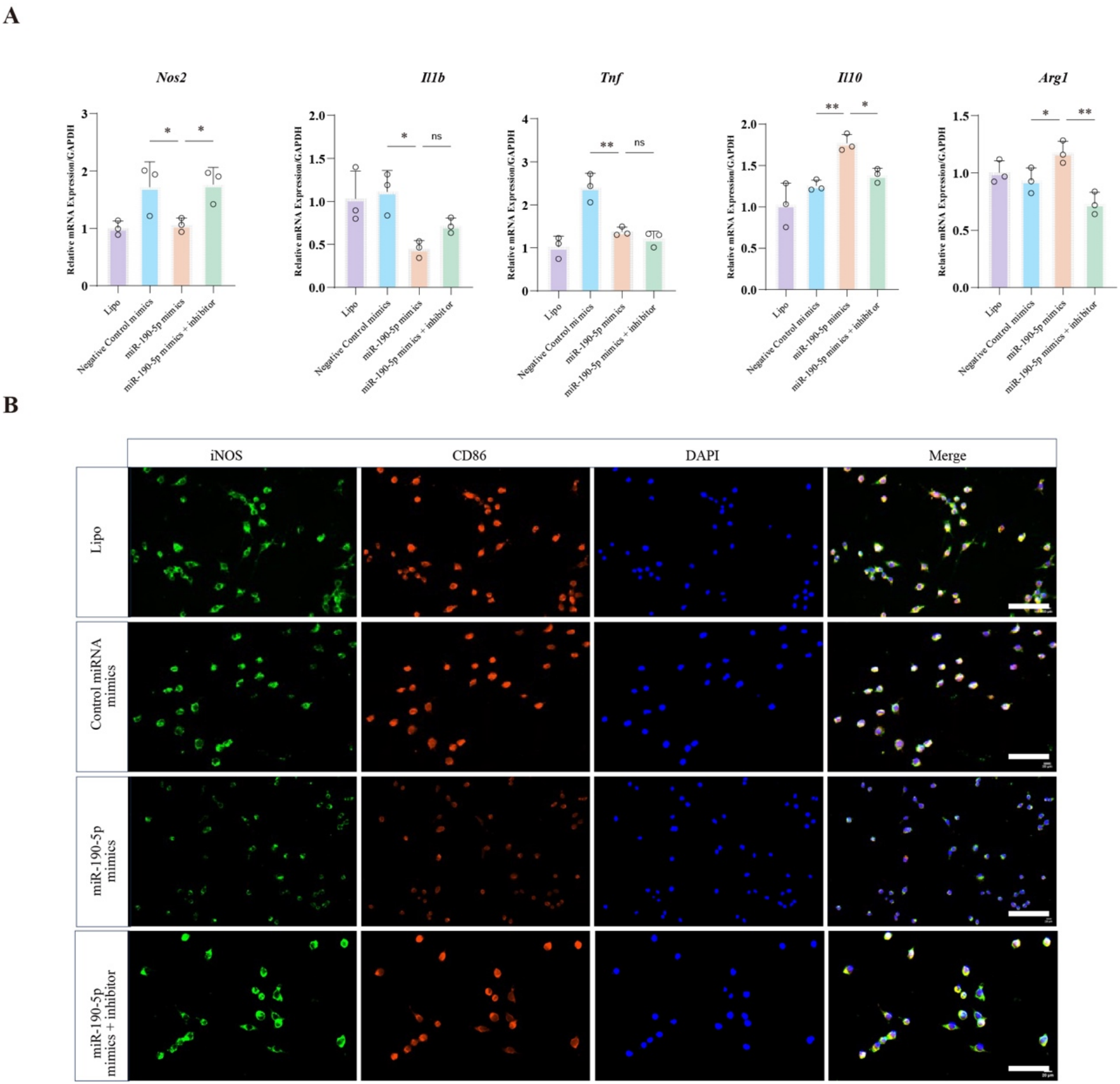
Sja-miR-190-5p suppresses the pro-inflammatory gene expression in Kupffer cells. ImKCs were treated with transfection reagent alone (Lipo) or transfected with control miRNA mimics, sja-miR-190-5p mimics, or sja-miR-190-5p mimics and sja-miR-190-5p inhibitor. **(A)** RT-qPCR analysis of the expression of *Nos2*, *Il1b*, *Tnf*, *Il10*, and *Arg1*. **(B)** Representative immunofluorescence results of iNOS and CD86 in ImKCs transfected with control miRNA mimics, sja-miR-190-5p mimics, or sja-miR-190-5p mimics combined with the sja-miR-190-5p inhibitor as well as Lipofectamine alone (Lipo). Nuclei were counterstained with DAPI (blue). Scale bars, 100μm. Data are presented as mean ± SD. ns, not significant; \**P* < 0.05, \*\**P* < 0.01, \*\*\**P* < 0.001.

### 3.4. Sja-miR-190-5p-modulated Kupffer cells inhibit HSC activation, proliferation and migration

Having established that sja-miR-190-5p alters KC functions, we next investigated whether the changes in Kupffer cell influence HSC activation. Conditioned medium (CM) was collected from differently treated ImKCs (Lipo, Control mimics, sja-miR-190-5p mimics, sja-miR-190-5p mimics + sja-miR-190-5p inhibitor) and then applied to JS1 cells (**Fig. 4A**). RT-qPCR analyses indicated that CM from sja-miR-190-5p mimics-transfected Kupffer cells significantly reduced the transcript levels of *Acta2, Col1a1, Col3a1, Tgfb1,* and *Timp1* in JS1 cells, whereas these effects were reversed by CM from KCs co-transfected with sja-miR-190-5p mimics and sja-miR-190-5p inhibitor (**Fig. 4B**). Immunofluorescence analysis further confirmed decreased expression of α-SMA and Collagen I/III in JS1 cells treated with CM from the sja-miR-190-5p mimics group, while CM from the co-transfection group with sja-miR-190-5p mimics and sja-miR-190-5p inhibitor partially restored their expression (**Fig. 4C**). In addition, CM from the sja-miR-190-5p mimics group markedly suppressed JS1 cell proliferation (**Fig. 4D**) and migration (**Fig. 4E and 4F**). Overall, these results suggested that sja-miR-190-5p-modulated KCs regulate HSC activation through their conditioned medium.

**Figure 4.**
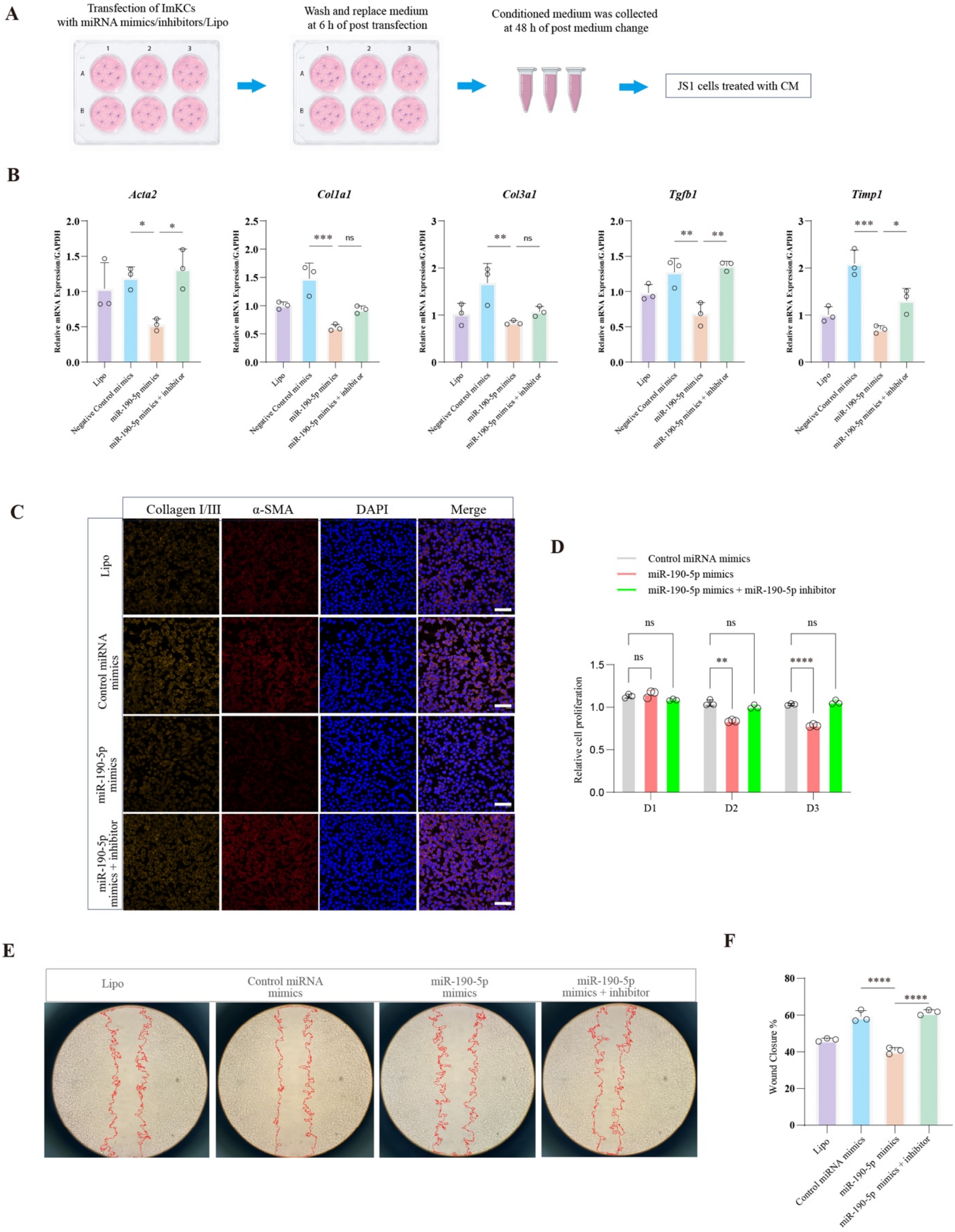
Sja-miR-190-5p-modulated Kupffer cells inhibit HSC activation, proliferation and migration. (A) Schematic illustration of the collection of conditioned medium (CM) from ImKCs subjected to four different treatments (Lipo, control miRNA mimics, sja-miR-190-5p mimics, and sja-miR-190-5p mimics + inhibitors) and subsequent treatment of JS1 cells with the corresponding CM. (B) RT-qPCR analysis of transcript levels of *Acta2*, *Col1a1*, *Col3a1*, *Tgfb1*, and *Timp1* in JS1 cells treated with ImKC CM. (C) Immunofluorescence analysis of Collagen I/III (yellow) and α-SMA (red) in JS1 cells after treatment with CM collected from ImKCs transfected with sja-miR-190-5p mimics. Nuclei were counterstained with DAPI. Scale bars, 50μm. (D) CCK-8 assay showing the proliferation of JS1 cells after treatment with ImKC CM. (E) Wound-healing assay showing the migration of JS1 cells after treatment with ImKC CM. (F) Quantitative analysis of result from (E) using ImageJ. Data in B, D and E are presented as mean ± SD. ns, not significant; \**P* < 0.05, \*\**P* < 0.01, \*\*\**P* < 0.001, \*\*\*\**P* < 0.0001.

### 3.5. EVs from sja-miR-190-5p mimics-transfected Kupffer cells inhibit HSC activation, proliferation and migration

Given the inhibitory effects of conditioned medium from sja-miR-190-5p mimics-transfected ImKCs on HSC activation, proliferation and migration, we next determined whether extracellular vesicles (EVs) contribute to these effects. EVs were isolated from the conditioned medium of ImKCs transfected with either control miRNA mimics or sja-miR-190-5p mimics. A portion of the EVs derived from sja-miR-190-5p mimic-transfected ImKCs was heat-inactivated and used as an additional control. Transmission electron microscopy (TEM) validated the isolated EVs showing typical cup-shaped vesicles **(Fig. 5A**). EVs derived from sja-miR-190-5p mimics-transfected ImKC CM significantly reduced the mRNA levels of *Acta2*, *Col1a1*, *Col3a1*, *Tgfb1*, and *Timp1* in JS1 cells compared with those derived from control miRNA mimic-transfected ImKCs (**Fig. 5B**). Consistently, wound healing and CCK-8 assays indicated that EVs from sja-miR-190-5p mimics-transfected ImKC CM significantly inhibited JS1 cell migration and proliferation (**Fig. 5C, D and E**). These results demonstrate that EVs from sja-miR-190-5p mimics-transfected Kupffer cells play a regulatory role in HSC activation, proliferation and migration.

**Figure 5.**
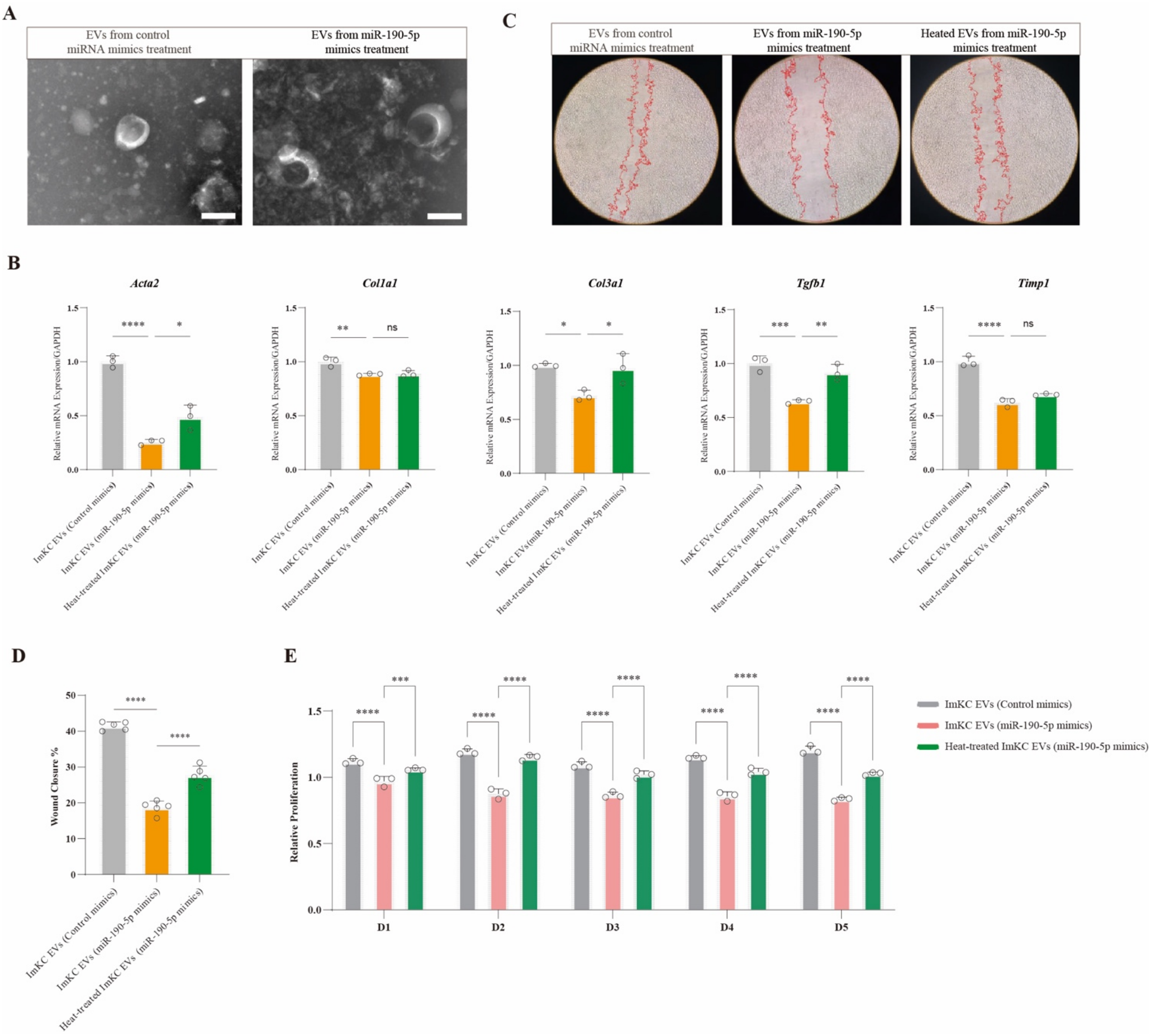
EVs from sja-miR-190-5p mimics-transfected Kupffer cells inhibit HSC activation, proliferation and migration. (A) Transmission electron microscopy analysis of morphology of EVs isolated from conditioned medium of ImKCs transfected with control miRNA mimics and sja-miR-190-5p mimics. Scale bars, 200 nm. (B) RT-qPCR analysis of transcript levels of *Acta2*, *Col1a1*, *Col3a1*, *Tgfb1*, and *Timp1* in JS1 cells treated with EVs from sja-miR-190-5p mimics CM and controls. (C) Representative images of wound healing assays in JS1 cells following the indicated EV treatments. (D) Quantitative analysis of the results (C) by ImageJ. (E) Relative proliferation of JS1 cells following the indicated EV treatments, as assessed by the CCK-8 assay over five days. Data in B, D and E are presented as mean ± SD. ns, not significant; \**P* < 0.05, \*\**P* < 0.01, \*\*\**P* < 0.001, \*\*\*\**P* < 0.0001.

### 3.6. Transcriptome analysis reveals *Arpc5* as a target of sja-miR-190-5p

To gain insight into the regulatory mechanism of sja-miR-190-5p, we transfected ImKC cells with sja-miR-190-5p mimics and performed RNA-seq to determine altered expressed genes. The results indicated that there were 115 upregulated and 162 downregulated genes (**Fig. 6A, 6B, 6C**). Gene Set Enrichment Analysis (GSEA) of the ranked transcriptome (NES < 0, BH-adjusted *p* < 0.05) revealed negative enrichment in metabolic processes, led by GO BP terms such as cholesterol efflux and fatty acid/organic acid catabolism, GO MF enrichment in calcium ion binding, and KEGG pathways including ABC transporters, the adipocytokine signaling pathway, and glycine, serine and threonine metabolism (**Fig. 6D**). These metabolic shifts may reflect an immunometabolic state accompanying sja-miR-190-5p overexpression, prompting us to search for direct post-transcriptional targets that could link KC reprogramming to HSC inhibition. To identify putative target of sja-miR-190-5p, the downregulated genes were subjected to miRNA target prediction using miRDB and TargetScan (**Fig. 6E**). The results indicated *Arpc5* could be a target of sja-miR-190-5p.

**Figure 6.**
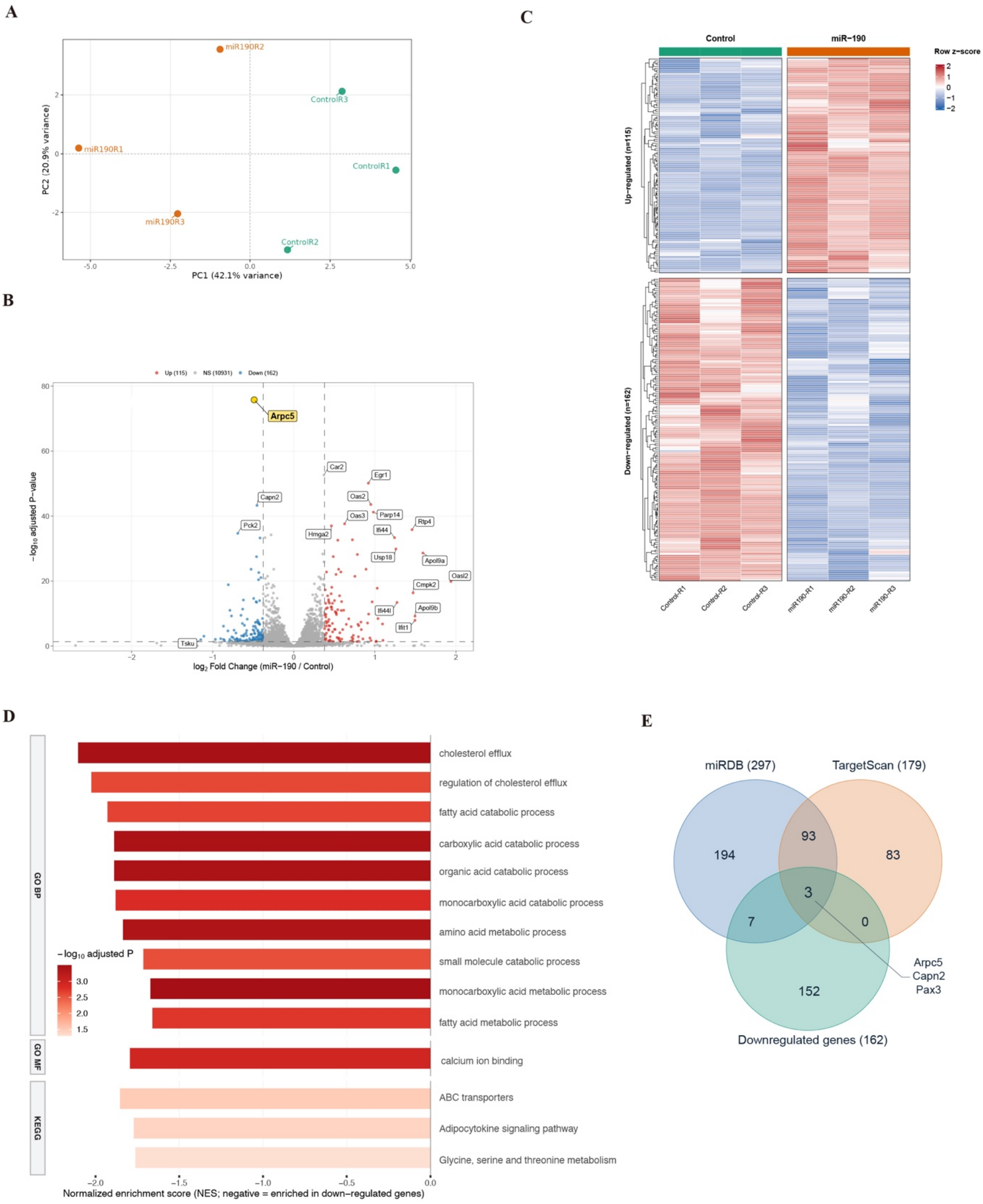
Transcriptome analysis identifies *Arpc5* as a candidate target of sja-miR-190-5p. (A) PCA analysis of RNA-seq data. (B) Volcano plot showing differentially expressed genes (DEGs) between control miRNA mimics- and sja-miR-190-5p mimics-treated KCs. (C) Heatmap showing differentially expressed genes (DEGs) between control miRNA mimics- and sja-miR-190-5p mimics-treated KCs in three replicates. (D) GSEA-based bar plot showing negatively enriched GO terms and KEGG pathways in sja-miR-190-5p mimic-transfected ImKCs compared with control miRNA mimic-transfected ImKCs. (E) Venn diagram showing the overlap among sja-miR-190-5p target genes predicted by miRDB and TargetScan and downregulated DEGs, identifying *Arpc5* as a candidate target.

### 3.7. Sja-miR-190-5p-Arpc5 axis regulates cytoskeletal organization and phagocytic activity in Kupffer cells

To further corroborate *Arpc5* as a target of sja-miR-190-5p, we first examined whether *Arpc5* was downregulated in the livers of *S. japonicum*-infected mice. RT-qPCR analysis of both the livers and the isolated primary Kupffer cells indicated that *Arpc5* was significantly decreased as compared with their corresponding controls (**Fig. 7A**). Similarly, transfection with sja-miR-190-5p mimics in ImKC cells markedly decreased *Arpc5* expression, whereas co-transfection with sja-miR-190-5p inhibitor partially restored its expression (**Fig. 7B**). Given that ARPC5 is a core component of the Arp2/3 complex, which plays an essential role in actin nucleation, branching, and cytoskeletal remodeling [20, 21], we next examined whether sja-miR-190-5p-mediated *Arpc5* suppression was accompanied by alterations of F-actin organization in Kupffer cells. Immunofluorescence staining results showed that F-actin was mainly distributed along the cell cortex in control treatments (Lipo alone and control miRNA mimics), whereas transfection of sja-miR-190-5p mimics resulted in obvious filamentous structures (**Fig. 7C**). This alteration was partially reversed in the cells that were co-transfected with sja-miR-190-5p inhibitor. Next, we evaluated the phagocytic activity of ImKC cells and found that it was significantly reduced following sja-miR-190-5p mimic transfection, whereas inhibitor co-transfection partially reversed the reduction (**Fig. 7D and E**). Together, these results suggest that sja-miR-190-5p could regulate actin cytoskeleton remodeling by targeting *Arpc5* in Kupffer cells.

**Figure 7.**
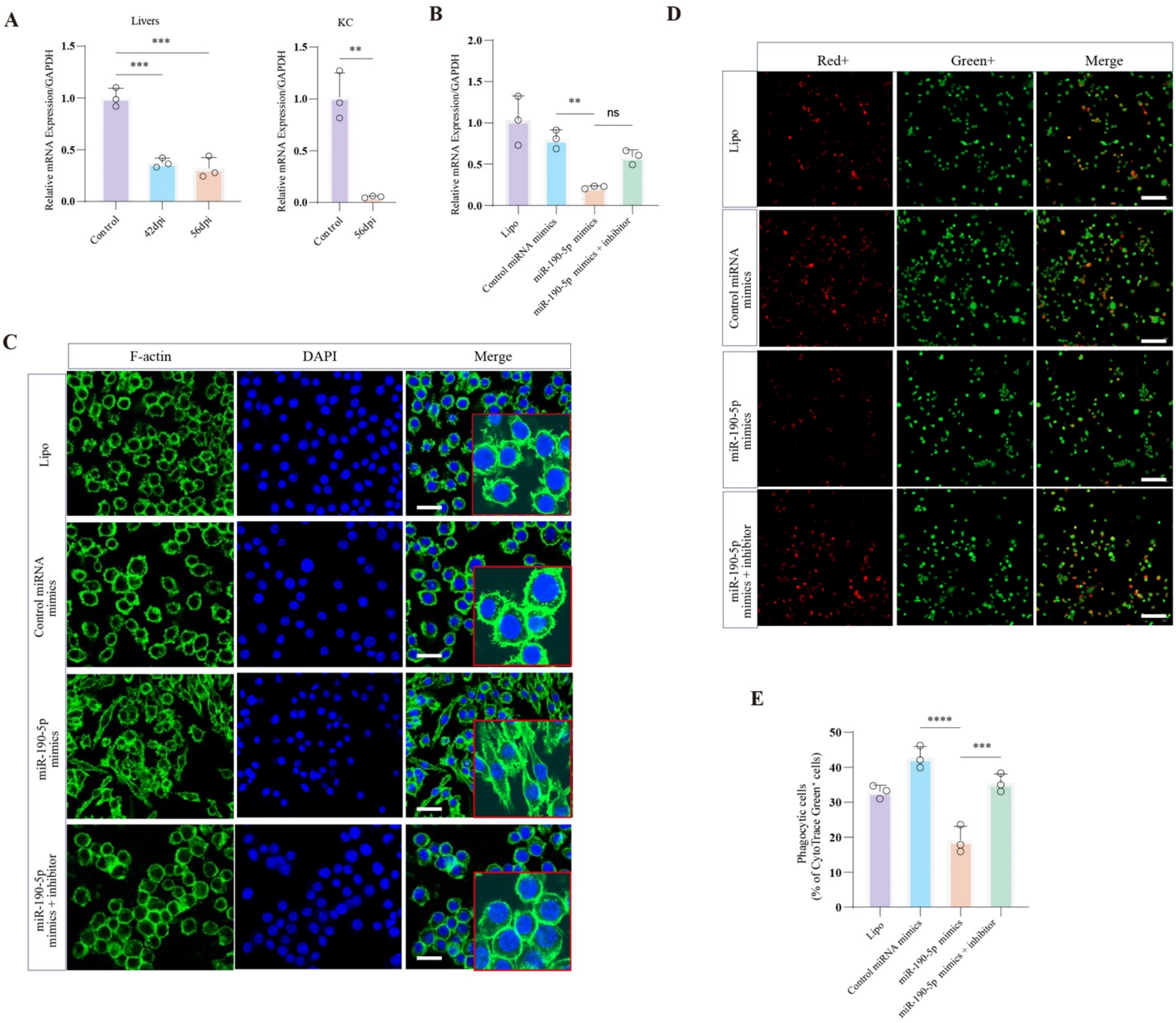
Sja-miR-190-5p regulates *Arpc5* expression and alters Kupffer cell cytoskeletal organization. (A) RT-qPCR analysis of *Arpc5* expression in liver tissues from control and *S. japonicum*-infected mice at 42 and 56 dpi, and in primary KCs isolated from control and infected mice (56 dpi). (B) RT-qPCR analysis of the transcript level of *Arpc5* in ImKCs treated with Lipofectamine alone or transfected with control miRNA mimics, sja-miR-190-5p mimics, or sja-miR-190-5p mimics combined with the sja-miR-190-5p inhibitor. (C) Representative fluorescence images of F-actin in ImKCs after sja-miR-190-5p mimics treatment. Scale bars, 20μm. (D) Representative fluorescence images showing the phagocytic activity of ImKCs following the indicated treatments. Red fluorescence indicates latex beads, and green fluorescence indicates viable cells. Scale bars, 20 μm. (E) Quantitative analysis of result from (D) using ImageJ. Live cells are shown in green and latex beads are shown in red. Data in A, B and E are presented as mean ± SD. ns, not significant; \*\**P* < 0.01, \*\*\**P* < 0.001.

### 3.8. *Arpc5* suppression in Kupffer cells influences hepatic stellate cell activation

To further validate the effect of sja-miR-190-5p-mediated *Arpc5* suppression in KCs, we designed a specific siRNA to target *Arpc5*. RT-qPCR results showed that *Arpc5* expression was significantly reduced at 24, 36, and 48 h after transfection of *Arpc5* siRNA compared with the negative-control siRNA, with the greatest reduction observed at 48 h. Further RT-qPCR analysis showed that *Arpc5* silencing significantly decreased the transcript levels of *Nos2* and *Tnf* and increased *Il10* expression, whereas *Il1b* and *Arg1* expression showed no significant changes at 48 h post-transfection (**Fig. 8A**). Next, we examined whether *Arpc5* suppression affected F-actin organization and phagocytic activity in KCs. F-actin staining revealed altered cytoskeletal organization in *Arpc5*-silenced cells, with a more elongated morphology and prominent filamentous protrusions compared with control cells (**Fig. 8B**). Similarly, *Arpc5* silencing significantly reduced the proportion of red fluorescence-positive KCs compared with the negative-control siRNA group, indicating reduced phagocytic activity (**Fig. 8C and 8D**).

**Figure 8.**
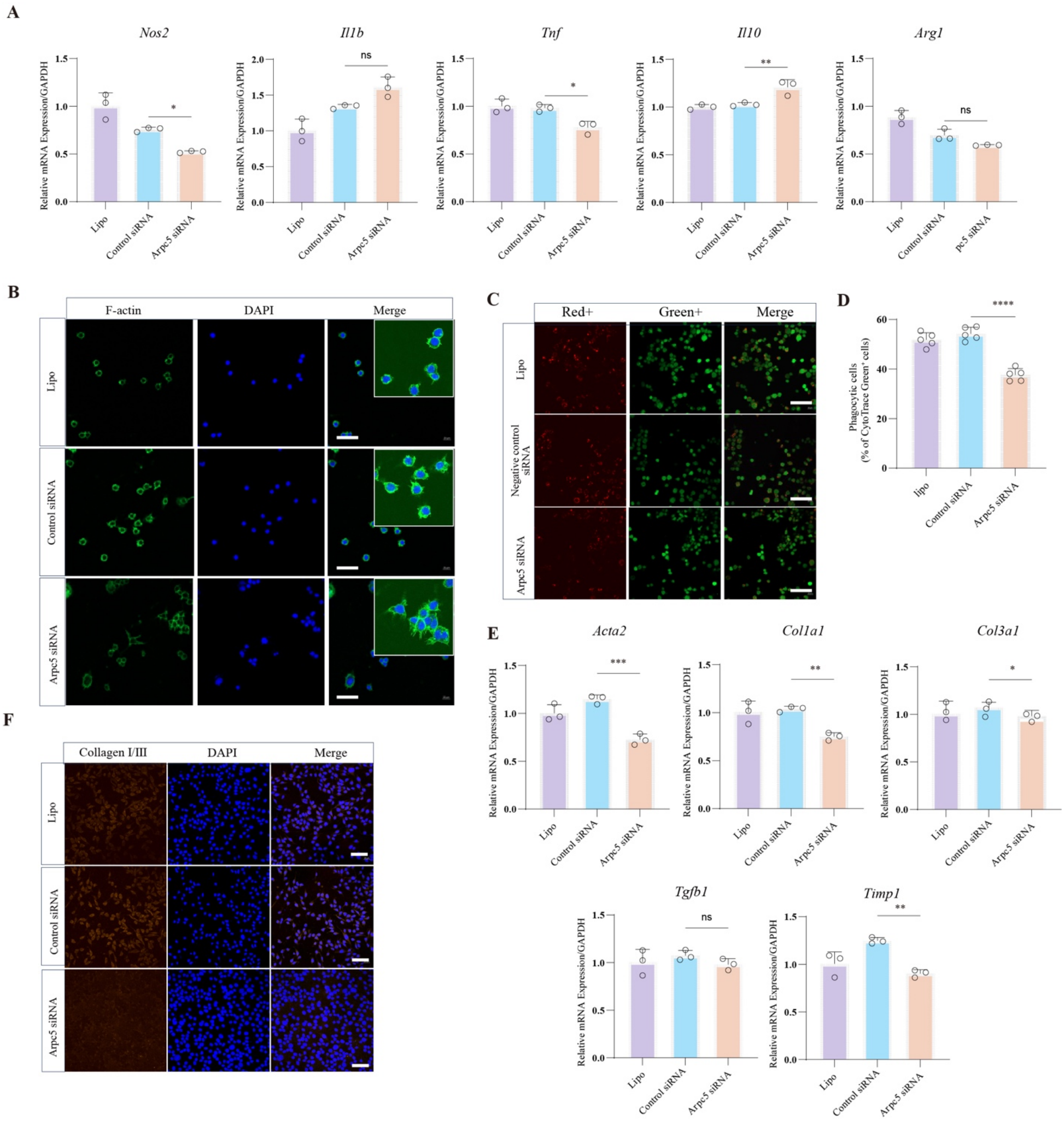
*Arpc5* suppression alters ImKC polarization and the effects of ImKC-conditioned medium on HSC activation. (A) Relative mRNA expression levels of *Nos2*, *Il1b*, *Tnf*, *Il10*, and *Arg1* in ImKCs treated with Lipofectamine alone or transfected with control siRNA or *Arpc5* siRNA. (B) Representative fluorescence images of F-actin organization in ImKCs following the indicated treatments. F-actin is shown in green and nuclei in blue. Insets show magnified views. Scale bars, 20μm. (C) Representative fluorescence images of phagocytic activity in ImKCs following the indicated treatments. Red fluorescence indicates latex beads, and green fluorescence indicates viable cells. Scale bars, 50μm. (D) Quantification of the percentage of phagocytic ImKCs in (C). (E) RT-qPCR analysis of the activation-related genes in JS1 cells treated with conditioned medium collected from ImKCs 48 h after siRNA knockdown. (F) Representative immunofluorescence images of collagen I/III in JS1 cells treated with the corresponding conditioned medium. Nuclei were counterstained with DAPI (blue). Scale bars, 50μm. Data in A, D and E are shown as mean ± SD. ns, not significant, \**P* < 0.05, \*\**P* < 0.01, and \*\*\**P* < 0.001.

To determine whether *Arpc5* knockdown in Kupffer cells affects HSC activation, the culture medium of ImKCs was replaced 48 h after siRNA transfection. After an additional 48 h of culture, the conditioned medium was collected and applied to JS1 cells. Compared with CM from control siRNA-transfected cells, CM from *Arpc5*-silenced Kupffer cells significantly reduced the expression of *Acta2*, *Col1a1*, *Col3a1* and *Timp1* in JS1 cells, while *Tgfb1* expression remained unchanged (**Fig. 8E**). Immunofluorescence analysis further validated reduced expression of Collagen I/III signals in JS1 cells treated with CM from *Arpc5*-silenced Kupffer cells (**Fig. 8F**). Collectively, these results indicate that *Arpc5* suppression modulates inflammatory gene expression in Kupffer cells and then the resulting medium influences HSC activation.

## 4. Discussion

Accumulating evidence indicates that schistosome EV-associated miRNAs participate in cross-species regulation of host immune responses and hepatic fibrosis. Studies on adult worm-derived EVs have revealed diverse effects on host cells. For example, *S. japonicum* EV-associated miR-125b and bantam promote monocyte proliferation and TNF-α production by regulating host target genes[12]. *S. mansoni* EV-associated miR-10 suppresses Th2 differentiation by targeting MAP3K7 and inhibiting NF-κB activity[22]. Adult *S. japonicum* EVs also deliver sja-let-7 to HSCs, attenuating HSC activation and hepatic fibrosis through targeting *Col1a2* and downregulating TGF-β/Smad signaling[10]. Overall, these studies indicated that worm-derived EV miRNAs can regulate the functions of host immune cells and HSCs.

While these studies establish important roles for adult worm-derived EV miRNAs in host regulation, egg-derived EV miRNAs are particularly important because eggs trapped in the liver are central to granuloma formation and subsequent fibrotic remodeling. This close association with hepatic lesions provides a strong rationale for investigating how egg-derived EV cargo modulates host immune cells and neighboring HSCs. Previous studies have shown that sja-miR-2162, sja-miR-1, and egg-derived miR-30 promote HSC activation and hepatic fibrosis[11, 23, 24], whereas sja-miR-71a exerts inhibitory effects[8, 10]. These results suggested egg EV associated miRNAs could exert multiple different effects depending on their targets and cellular contexts. In the present study, we confirmed that schistosome sja-miR-190-5p is present in egg EVs and show relatively high abundance in KCs and HSCs from *S. japonicum*-infected mice.

Additionally, we found that sja-miR-190-5p can directly inhibit HSC activation, proliferation and migration. Since HSC activation is also influenced by the surrounding hepatic microenvironment, particularly by KCs [13, 14], we deduced that sja-miR-190-5p may also regulate HSC activation through KCs. As expected, we found that EVs derived from sja-miR-190-5p mimic-transfected KCs inhibited HSC activation, proliferation and migration. Interestingly, heat-inactivated EVs attenuated the inhibitory effects of KC-derived EVs, indicating that the functional role of KC-derived EVs contributes to the suppression of HSC activation although the exact factors need to be further elucidated.

To further explore the molecular mechanisms by which sja-miR-190-5p regulates KC functions, we performed transcriptome sequencing of ImKCs transfected with control mimics or sja-miR-190-5p mimics. Combined analysis of the RNA-seq data and miRNA target prediction, we identified *Arpc5* as a potential target of sja-miR-190-5p. ARPC5 is a subunit of the Arp2/3 complex, which plays an important role in actin polymerization and cytoskeletal remodeling[20, 21]. In macrophages, actin cytoskeletal remodeling is closely associated with phagocytosis, cell migration and adhesion. Rotty et al. demonstrated that disruption of the Arp2/3 complex impaired integrin-dependent phagocytosis in macrophages[25]. In our study, the alteration of F-actin organization and reduced phagocytic activity observed in both sja-miR-190-5p-transfected and *Arpc5*-silenced KCs suggest that *Arpc5* may contribute to the regulation of KC functions by sja-miR-190-5p. Moreover, conditioned medium from *Arpc5*-silenced KCs also inhibited HSC activation. Given the inhibitory effects of EVs derived from sja-miR-190-5p mimics-transfected KCs on HSCs, it is possible that Arpc5-mediated cytoskeletal remodeling may contribute to the secretion, architecture, and composition of EVs, which need to be further investigated.

In conclusion, our findings demonstrated that *S. japonicum* egg EV derived sja-miR-190-5p can not only directly inhibit HSC activation but also perform indirect suppression through the modulation of KC functions that could be a dominant role. *Arpc5* was identified as a target of sja-miR-190-5p that highlights actin cytoskeletal remodeling in KCs is associated with cell functions and ultimately affects HSC activation.

## Acknowledgements

This study was, in part or in whole, supported by the National Natural Science Foundation of China (Grants No. 32361133554 GC) and the Fundamental Research Funds for the Central Universities (PA2024000471 to GC). The study is also sponsored by Shanghai Tongji University Education Development Foundation.

## Data Availability Statement

The data that support the findings of this study are available from the corresponding author upon reasonable request.

